# Animal Migration in the Big Data era: can migratory behaviour be identified by automated routines?

**DOI:** 10.64898/2026.12.16.774605

**Authors:** Francesca Cagnacci, Federico Ossi, Charlotte Vanderlocht, Fatima Hachem, Frederik Franke, Christian Zehner, Gioele Passoni, Nadège Bonnot, Marco Heurich, Alain Licoppe, Steffen Mumme, Andras Nahlik, Sonia Said, Johannes Signer, Nikica Šprem, Peter Sunde, Tamas Tari, Johanna Arnold, Niko Balkenhol, Julien Fattebert, Claude Fischer, Mark Hewison, Anders Janremo, Pascal Marchand, Nicolas Morellet, Atle Mysterud, Luca Pedrotti, Maryline Pellerin, Robin Sandfort, Maria Damiani, Stefano Focardi, Wibke Peters

## Abstract

**Background:** Migration is a movement behaviour adopted by several species to cope with environmental spatio-temporal heterogeneity that has a critical role in ecosystemic dynamics. Climate and global change are shifting this heterogeneity, so understanding how animal migration can be affected in turn requires the analysis of large scale multi-population and multi-species datasets. Automated routines are customarily applied to this aim, but their application comes with challenges. In particular, there is increasing awareness on the risk of misclassifications due to the complexity of migratory behaviour. Here, we propose to treat these routines as typical measuring exercises and we quantify the accuracy, precision and consistency for three of them in the discrimination among migration, residency, and dispersal behaviour for a large partial migratory ungulate.

**Methods:** We classified the movement tactic of 260 annual trajectories from 21 European red deer (*Cervus elaphus*) populations using the Net Squared Displacement (‘NSD*’*) modelling, a spatio-temporal clustering algorithm (‘MigrO/Stop@*’*), and a segmentation procedure (‘Segmentation*’*). For reference, we asked two groups of experts of animal movement to perform a visual individual assessment of the trajectories, one group with a minimal knowledge of the study system (uninformed experts), the other sharing a definition of migration and more complete information on animal trajectories (informed experts, considered as ground truth). We performed an inter-rater reliability (IRR) analysis to assess the precision and accuracy of classification of movement tactics by the experts and the automatic routines. Lastly, we assessed the consistency of classification across movement behaviours using a multiple correspondence analysis.

**Results:** The precision in the classification among informed experts was high (*κ*=0.77), while among uninformed experts it was relatively low (*κ*=0.34) and sensitive to outliers. The accuracy of classifications by uninformed experts with respect to the informed ones was good (*κ*=0.65). ‘MigrO/Stop@’ and ‘Segmentation’ had a good precision among them (*κ*=0.64), and good accuracy with respect to the ground truth (*κ*_MigrO/Stop@_=0.71, *κ*_Segmentation_=0.68). On the contrary, ‘NSD’ had low accuracy (*κ*=0.28) and it lowered the precision across the three routines drastically (*κ*=0.29). The Correspondence Analysis evidenced that, in general, residency, migration and dispersal were well discriminated from each other by all methods, with the exception of dispersal for ‘NSD’.

**Conclusion:** We have shown that at least some automated methods could classify movement behaviour with good precision and accuracy. The classification inconsistencies should not be overlooked, as they may be rooted both in routine implementation and assumptions, and in inherent complexity of movement. Migration cannot be limited to dichotomic descriptions, rather it belongs to a continuum of behaviours. Despite some formal and conceptual attempts, an automated classification index based on this continuum is not customarily applied and would be needed. Alternatively, a combination of methods with human supervision should avoid most obvious misclassifications. In view of AI-based routines becoming more common, it is important to keep a strong link between classification methods and ecology.

## BACKGROUND

Rapid climate change and anthropogenic land use modifications are reshaping ecosystems worldwide, forcing wildlife populations to locally cope through physiological or behavioural tolerance (Huey et al. 2012; Semenzato et al. 2021), or to respond by adjusting fine scale behaviour in space or time (Tucker et al. 2018; Gaynor et al. 2018), or by shifting geographic ranges altogether (Rushing et al. 2020). Migration is a common movement strategy which allows animals to cope with predictable resource heterogeneity in space and time, and is therefore particularly sensitive to these rapid anthropogenic disruptions (Robinson et al. 2009; Kubelka et al. 2022). Yet migration is part of a wide behavioural gradient including other movement tactics such as residency, dispersal, or nomadism (Fryxell and Sinclair 1988; Ball et al. 2001; Gurarie et al. 2017; Berg et al. 2019), and variation across populations and across individuals within the same population is common. Partially migratory populations, in which migratory and resident tactics coexist, are ideal study systems to observe this behavioural gradient and its environmental sensitivity (Chapman et al. 2011; Cagnacci et al. 2011; Xu et al. 2021). However, establishing the direct links between migration and anthropogenic constraints, which is necessary for generalisable predictions and effective conservation and management, requires comparing multiple populations per species across a wide range of climatic and environmental conditions (Trierweiler et al. 2014; Peters et al. 2019).

Such a large scale approach comes with challenges, in particular: (1) it requires movement datasets from large data repositories (e.g. Euromammals, Urbano & Cagnacci on behalf of the Euromammals Collaborative Initiative 2021; Arctic Animal Movement Archive, Davidson et al. 2020); Movebank, Kays et al. 2022); (2) it relies on standardized and repeatable migration classification methods, (3) which in turn depend on a shared definition of migration, at least with respect to the scope of each study.

Migration research largely focuses on seasonal use of separated ranges linked by to-and-fro movements (Dingle and Drake 2007), which are particularly affected by shifts in environmental conditions (Leblond et al. 2016; Kauffman et al. 2021). However, migration remains a complex phenomenon, and previous work has shown that movement tactics can be inconsistently classified, especially in partially migratory populations (Cagnacci et al. 2016; Peters et al. 2017; Spitz et al. 2017). Such inconsistencies may arise due to methodological differences between classification methods, diverging definitions of migration, or due to the inherent difficulty of classifying a continuous phenomenon into binary categories: indeed, migration is better viewed as a continuum of movement tactics of which residence and migratory tactics are the end points, but where intermediate tactics exist as well (Ball et al. 2001; Cucherousset et al. 2005; Cagnacci et al. 2011; van de Kerk et al. 2021). Because of these difficulties, some studies have preferred to abandon automatisation and repeatability, and at least partly rely on an expert-based, intuitive description of migration, i.e. ‘eye-balling’ (e.g. Poor et al. 2012).

We here propose a quantitative evaluation of existing and commonly used methods to classify ungulate movement tactics belonging to the migration continuum, distinguishing migratory behaviour from residence and dispersal. Specifically, we applied three classification approaches based on automated routines and two expert-based approaches with visual observation. First, we applied three different automated, minimally supervised routines: Net Square Displacement (NSD) fitted to a set of *a priori* non-linear models (Spitz et al. 2017), SeqScan algorithm-based spatio-temporal clustering (Damiani et al. 2018; Hachem and Damiani 2024), and segmentation-based clustering procedure (Patin et al. 2020). We then compared their outputs to expert-based visual classification which was conducted by a first set of informed observers using a common definition of migration and disposing of environmental information and visual outputs of the automated routines (the authors, ‘informed experts’ hereafter); and by a second set of experts classifying all trajectories intuitively without being guided by any common definition and with no knowledge of the environmental context (‘uninformed experts’ hereafter).

To this end, we analyzed 260 red deer (*Cervus elaphus*) trajectories from 21 populations across a wide environmental gradient of the European continent. Red deer is a well-studied, partially migratory ungulate, with several independent studies describing a high level of movement plasticity (e.g. Mysterud et al. 2012; Martin et al. 2018; Peters et al. 2019). This, along with the availability of a large dataset (Euromammals/EUROREDDEER database; Urbano & Cagnacci on behalf of the Euromammals Collaborative Initiative 2021), made it a critical and suitable study case for our purposes.

The rationale of our quantitative comparison (see Fig.1 for an overview) included (i) the evaluation of the ***precision*** in the trajectory classification for the proposed approaches (informed experts’ visual classification; uninformed experts’ visual classification; the three automated routines); (ii) the assessment of the ***accuracy*** in the trajectory classification by the uninformed experts and the automated routines, using the informed experts’ assessment as a ground truth; (iii) an assessment of how **consistently** the movement tactics among residence, migration and dispersal are classified across the proposed approaches.

**Figure 1.**
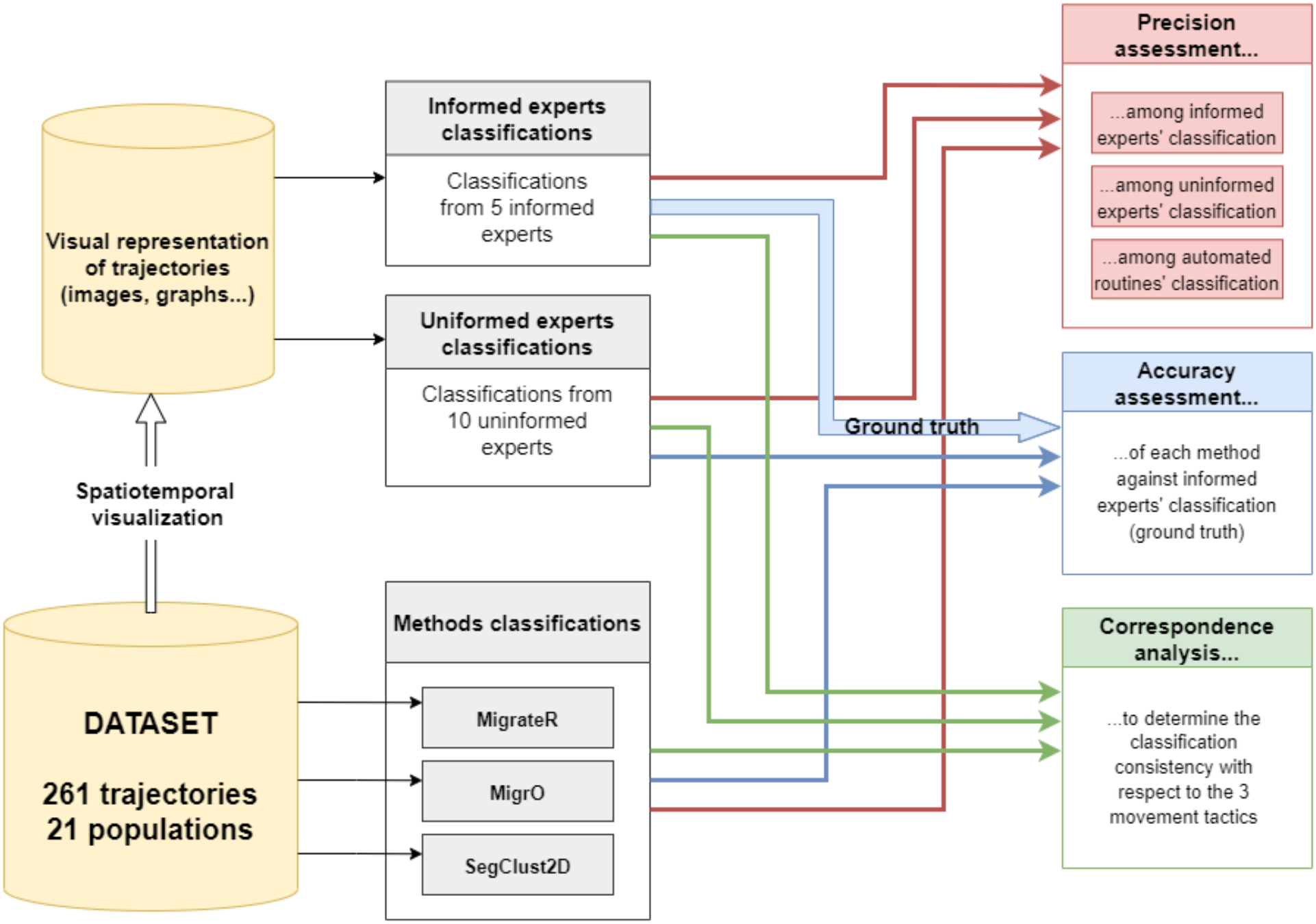
Conceptual figure summarising the workflow, including an overview of the rationale of our quantitative comparison.

We conclude by commenting on the lessons learnt from this exercise and by envisioning the needed advances in automated procedures to classify migration. In particular, we consider how these procedures could help bridge the gap between existing methods and the conceptualisation of movement behaviour along a continuum, including the operationalisation of its identification in practice. We do so in consideration of the critical value of such evaluations for the implementation of conservation and mitigation actions under global threats to this key animal behaviour (Kauffman et al. 2021).

## MATERIALS AND METHODS

### Sample populations and GPS data sets

953 GPS red deer trajectories from 534 individuals and 25 populations were initially extracted from the EUROREDDEER database (www.euroreddeer.org; Urbano & Cagnacci on behalf of the Euromammals Collaborative Initiative 2021). Following Bunnefeld et al. (2011), trajectories were subsampled randomly to one fix per day (‘thinning’) and split by study year (from March 1st of a given year to February 28th of the following year, following Peters et al. 2019) so that each trajectory contained at most 365 fixes. Trajectories with data-gaps longer than one week, with less than five fixes before March 1st or less than five fixes after January 31st were excluded from the analysis to avoid potential bias in the classification of the movement tactics. The final dataset included 260 annual trajectories from 191 animals from 21 European red deer populations (Fig.2; Appendix A) spanning across a wide latitudinal and longitudinal gradient (latitudinal range: 44.3816–61.2268; longitudinal range: 3.7557–17.5190) (Fig.2).

**Figure 2.**
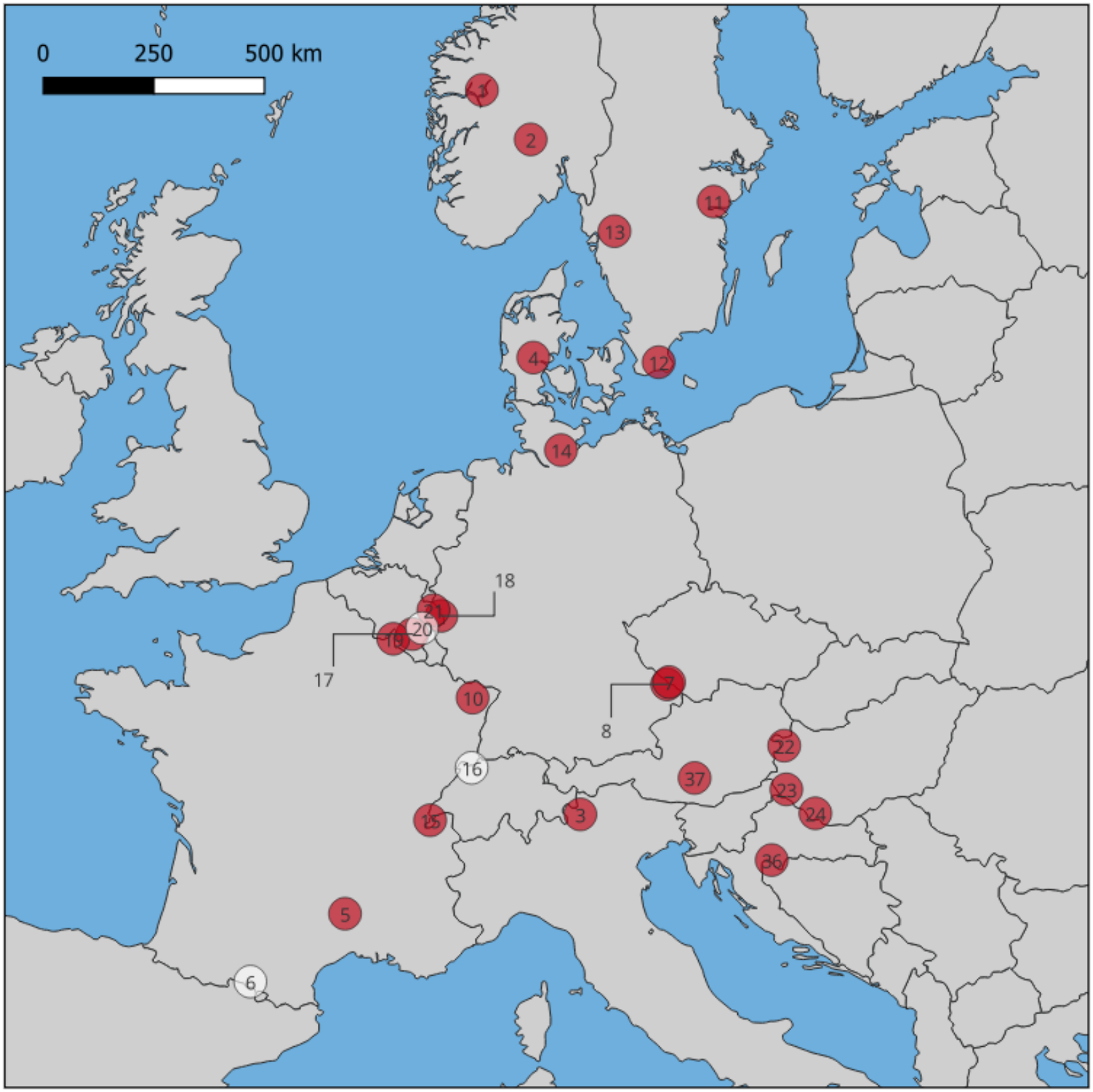
Within this study, GPS data from 21 red deer populations across Europe was analyzed. Red symbols illustrate populations that were included into the finalized dataset: 1 Sog og Fjordane, 2 Buskerud, 3 Stelvio, 4 Store Hjoellund, 5 Cevennes, 7 Sumava, 8 Bavarian Forest, 10 La Petite Pierre, 11 Kolmaden, 12 Skane, 13 Hunneberg, 14 Schleswig Holstein, 15 Versoix, 17 St. Hubert, 18 Elsenborn, 19 Croix Scale, 21 Hertogenwand, 22 Gyor Moson, 23 Zala, 24 Somogy, 36 Buzeta, 37 Nockberge. IDs and population names match those used by the EUROREDDEER database.

### Classification methods

We classified each red deer trajectory into resident, migratory or dispersal using three automated routines and two distinct expert-based visual approaches.

### Classification approach based on automated routines

#### Net Squared Displacement using migrateR – ‘NSD’

The first automated routine that we used was the NSD approach as proposed by Spitz et al. (2017). The NSD is calculated as the squared distance of each GPS fix from an initial location (Bunnefeld et al. 2011). For each animal trajectory, the NSD approach fits several non-linear models to the NSD plotted over time, where each model represents a different movement tactic (i.e. resident, migratory, mixed-migratory, disperser, nomad). Each trajectory is then classified into a movement tactic based on the best model selected using the Akaike Information Criteria (AIC). We parameterised the models by manually specifying the minimum time spent in the summer range, set to 30 days, and the minimum migration distance, set to 2 km (see Appendix B for details and for sensitivity analysis results). In order to allow the comparison with the other methods, trajectories that were classified as migratory and mixed migratory as well as disperser and nomadic were merged together and classified as migratory and disperser, respectively (Table 1). The NSD analyses were conducted using the R package *migrateR* (Spitz et al. 2017) in R version 3.5.1 (R Core Team 2018).

**Table 1.** Visual example of three individual-year trajectories (ID819_2010, ID116_2012, and ID369_2007) showing the different movement tactics under consideration: residency, migration and dispersal (respectively in columns). In each row, we report the animal locations drawn on a map, the 3D trajectories representation (in space and time), and a visual output for each automated routine that was implemented (‘NSD’, ‘MigrO/Stop@’, and ‘Segmentation’).

| **Examples** | **ID819_2010 – Resident** | **ID116_2012 – Migratory** | **ID369_2007 – Disperser** |
|---|---|---|---|
| Animal locations |  |  |  |
| 3D representation of the trajectories (in space and time) |  |  |  |
| ‘NSD’ output, coloured by month |  |  |  |
| Spatio-temporal clustering output (‘MigrO/Stop@’), coloured by stay regions |  |  |  |
| ‘Segmentation’ output (SegClust2D), coloured by state |  |  |  |

#### Spatio-temporal clustering algorithm – ‘MigrO/Stop@’

The second automated routine that we used was a spatio-temporal clustering algorithm to detect stay regions (Damiani et al. 2014, 2018), applied to migratory behaviour (Damiani et al. 2016) as firstly proposed in the QGIS plug-in *MigrO/Stop@* (Damiani et al. 2015) and later formalised as a cluster-based trajectory segmentation with local noise (Damiani et al. 2018; Hachem and Damiani 2024). To run the spatio-temporal clustering algorithm, trajectories were imported as XY data into QGIS version 2.18.28 (QGIS Development Team 2019). Stay regions are defined as dense areas that the animal has utilized with a defined minimum cumulative temporal continuity (presence). Stay regions are defined on the basis of three input parameters: the distance threshold (*ɛ*) (spatial constraint: the distance at which locations are identified as neighbors), the spatial density threshold (*N*) (density constraint: minimum number of neighbors to identify a dense area), and the presence threshold (*δ*) (temporal constraint: the minimum cumulative time spent by the animal within the dense area to consider it as a stay region, excluding excursions). Dense areas are defined recursively: two generic points P and Q are considered neighbors if the spatial distance between them is less or equal to *ɛ*. P is a core point of a dense area if it has at least *N* neighbors. The same may apply to Q, and so on. Therefore, a dense area has a minimum of *N* locations, but can build up to include many more. However, only dense areas with a minimum cumulative time *δ* between the oldest and most recent location, excluding excursions, are defined as ‘stay regions’. We set *ɛ* to twice the median step length (median euclidean distance between two successive fixes) computed across annual trajectories for each population, *N* to five, and *δ* to 30 days (see Appendix B for sensitivity analysis results). Trajectories with only one stay region were considered as resident, trajectories with two stay regions were classified as disperser and trajectories with three (typically winter – summer – winter) or more stay regions were considered as migratory (Table 1).

#### Segmentation

The third automated routine that we applied combined a segmentation analysis to identify spatio-temporal segments and an estimation of segments’ overlaps. The segmentation method is a bivariate extension of Lavielle’s method (Lavielle 1999) that uses XY coordinates and relies on dynamic programming for efficient segmentation. For the first step, segments were defined using the ‘segmentation’ function provided by the R package *segclust2d* (Patin et al. 2020). This approach detects significant change points in a time series (here, each geographical coordinate of an individual’s location corresponds to one day) which we used to identify spatio-temporal units corresponding to distinct ranges occupied successively by that individual, and linked by inter-range transitional movements. A maximum number of segments per trajectory was set to seven and a segment duration was constrained to a minimum duration of 14 days (corresponding to 14 locations) (see Appendix B for details and for sensitivity analysis results). Then, overlapping areas between two segments of a given trajectory were estimated using the Bhattacharyya’s affinity index, the absolute overlapping area between the two 90% kernel estimates of the segments’ utilization distribution and the proportion of overlapping area inside the 90% kernel estimates of the segment’s utilization distribution (function ‘kerneloverlap’ from the R package *adehabitatHR*; Calenge 2006). A Bhattacharyya’s affinity index of 0 corresponds to completely non-overlapping areas, while an index of 1 corresponds to identical utilization distribution. Finally, the large-scale movement category was defined for each trajectory according to the minimum Bhattacharyya’s affinity index and the minimum proportion of overlapping areas. Trajectories with a minimum Bhattacharyya’s affinity index lower than 0.2 and a minimum overlapping area lower than 20% were classified as migratory. Trajectories with a Bhattacharyya’s affinity index above 0.2 or a minimum overlapping area above 20% were classified as resident. Dispersers were defined as individuals with trajectories classified as migratory but with only 2 segments, or as individuals with trajectories with the third segment non overlapping with the first one (no return to seasonal range) (Table 1). These analyses were performed in R version 3.5.1 (R Core Team 2018).

#### Classification approaches based on expert-based visual observation (informed/uninformed)

The visual classification was performed by two different groups of observers: informed experts and uninformed experts.

The group of informed experts was composed of five members among the authors of this work who led the analysis on classification of movement tactics. The informed experts agreed *a priori* on a definition of migration, residency and dispersal at the annual scale before classifying the trajectories. Specifically, the informed experts defined: (i) migratory individuals as individuals using ranges that were spatially non-overlapping and temporally distinct for at least one month (e.g. Cagnacci et al. 2016); (ii) resident individuals as individuals with constant access to the entire home range throughout the period of time (e.g. Burt 1943); (iii) dispersers as individuals performing a shift in space without a return trip and thus no overlapping ranges (e.g. van de Kerk et al. 2021). The five informed experts then independently classified the 260 GPS trajectories relying on a combination of visual information derived from the three automated routines (see Appendix C).

The trajectories were also independently classified by 10 uninformed experts of ungulate movement ecology, who did not use any *a priori* definition of migration, residence and dispersal, and who were provided with minimum visual information (see Appendix C).

### Statistical Analyses

#### Assessment of precision and accuracy in the classification of individual trajectory (objectives (i) and (ii))

We performed an inter-rater reliability (IRR) analysis to assess the precision and accuracy of classification of movement tactics by the experts and the three automated routines (Hallgren 2012). While precision denotes the rate of agreement of several measurements within a given group of raters, the accuracy provides an estimate of the reliability of such raters by measuring the vicinity of the performed classification to the true value (ground truth). We measured both the precision and the accuracy by means of the Fleiss kappa coefficient (*κ*) (Fleiss et al. 2003), an extension of Cohen’s original kappa (Cohen 1960) which reports the degree of agreement between coders that is expected beyond chance (Hallgren 2012). Specifically, the Fleiss kappa coefficient is appropriate to assess the IRR between more than two raters when data is categorical, raters are independent, the outcome variables have the same categories and the design is fully-crossed (Fleiss et al. 2003; Hallgren 2012).

We assessed the precision in the classification of movement tactics by computing the Fleiss kappa coefficient (i) among the five informed experts, (ii) among the ten uninformed experts and (iii) among the three automated routines (Fig.1). Since both in the group of uninformed experts and among the three routines there was a biased rater, i.e. a rater whose classification substantially differed from those of the other raters (see Appendix D), we additionally computed the Fleiss kappa coefficient after removing the biased raters, to evaluate their impact on the precision of these two classification approaches.

We assessed the accuracy in the classification of movement tactics by computing the Fleiss kappa coefficient between the classification obtained by the five informed experts, which we considered as ground truth, against (i) each automated routine separately, and against (ii) the uninformed experts (Fig.1). We defined the ground truth by assigning to each trajectory the most frequent classification identified by the informed experts (e.g. if 3 out of 5 informed experts classified a trajectory as migratory, we considered that trajectory as ground truthed migratory). Analogously, we determined the most frequent classification among the ten uninformed experts for each of the 260 trajectories. We computed the Fleiss kappa coefficient between the uninformed experts’ most frequent classification and the ground truth. Similarly, we measured the accuracy of each of the three automatic routines against the ground truth. These analyses were performed using the R package *irr* (Gamer et al. 2012) in R version 3.5.1 (R Core Team 2018).

#### Correspondence Analysis (objective (iii))

We performed a multiple correspondence analysis (MCA) to visualize the consistency of classification (‘association’, in correspondence analysis terminology) of movement tactics across all approaches, i.e. the three automated routines, the informed experts and the uninformed experts. Each expert was associated separately to visualize inter-observer differences in the classification. MCA allows us to summarise a multivariate dataset in two-dimensional graphical form: visually, the values that are close to the origin show no association or, in other words, their Chi-squared residuals are close to zero. Instead, when values are visually close to each other in the same quadrant and far from the origin, they denote a positive association, indicating an agreement in the classification of a given movement tactic among the represented classification method(s). Conversely, values at odds (angular differences around 180°) are negatively associated, denoting a strong disagreement in the classification. In our MCA, we also built confidence ellipses to visualize the consistency in the classification for each given movement tactic. To this end, for each movement tactic, we drew an ellipse to retain at least all but 3 points, which was obtained by fitting to each movement tactic ellipse a different variable level of probability of the 1^st^ type error (⍺_dispersal_=10^-4^, ⍺_migration_=10^-3^, ⍺_residency_=10^-6^). MCA was performed using the software PROC CORRESP in SAS version 9.4 (SAS Institute Inc. 2013).

## RESULTS

According to the inter-rater reliability (IRR) analysis using the Fleiss kappa coefficient (*κ*), the precision in the classification among the five informed experts was excellent, with strong agreement beyond chance (*κ*=0.77, p<0.0001). The precision among the ten uninformed experts was rather poor (*κ*=0.34, p<0.0001), but increased to a fair level of agreement after removing one rater which the IRR analysis statistically identified as biased (Table D3) (*κ*=0.53, p<0.0001). The precision among the three automatic routines was rather poor (*κ*=0.29, p<0.0001), whereas the agreement between ‘MigrO/Stop@’ and ‘Segmentation’ routines was good beyond chance (*κ*=0.64, p<0.0001; see also Table D2).

The accuracy of the classification by uninformed experts was good, with substantial agreement beyond chance (*κ*=0.65, p<0.0001) with respect to the informed experts (ground truth). Both the automatic routines ‘MigrO/Stop@’ and ‘Segmentation’ denoted a good accuracy (*κ*=0.71, p<0.0001 and *κ*=0.68, p<0.0001, respectively), which instead was low for the automatic routine ‘NSD’ (*κ*=0.28, p<0.0001).

The Correspondence Analysis evidenced that, overall, the three movement tactics under investigation were well discriminated from each other, as shown by the lack of overlap between ellipses on the biplot along the first two dimensions (30.6% and 27.0% of total inertia explained, respectively) (Fig.4). The classification among methods was more consistent for migration and residency than for dispersal, as observable from the size of the three ellipses. In particular, we observed that the ‘NSD’ automated routine less clearly separated migration along the two main axes, and tended to associate dispersal with residency (Fig.4). When looking at the consistency in the classification among experts, we observed a higher variability among the uninformed experts than among the informed ones. In particular, two uninformed experts classified trajectories as migratory that other experts had classified as dispersal (red stars near the blue ellipse in Fig.4).

**Figure 4.**
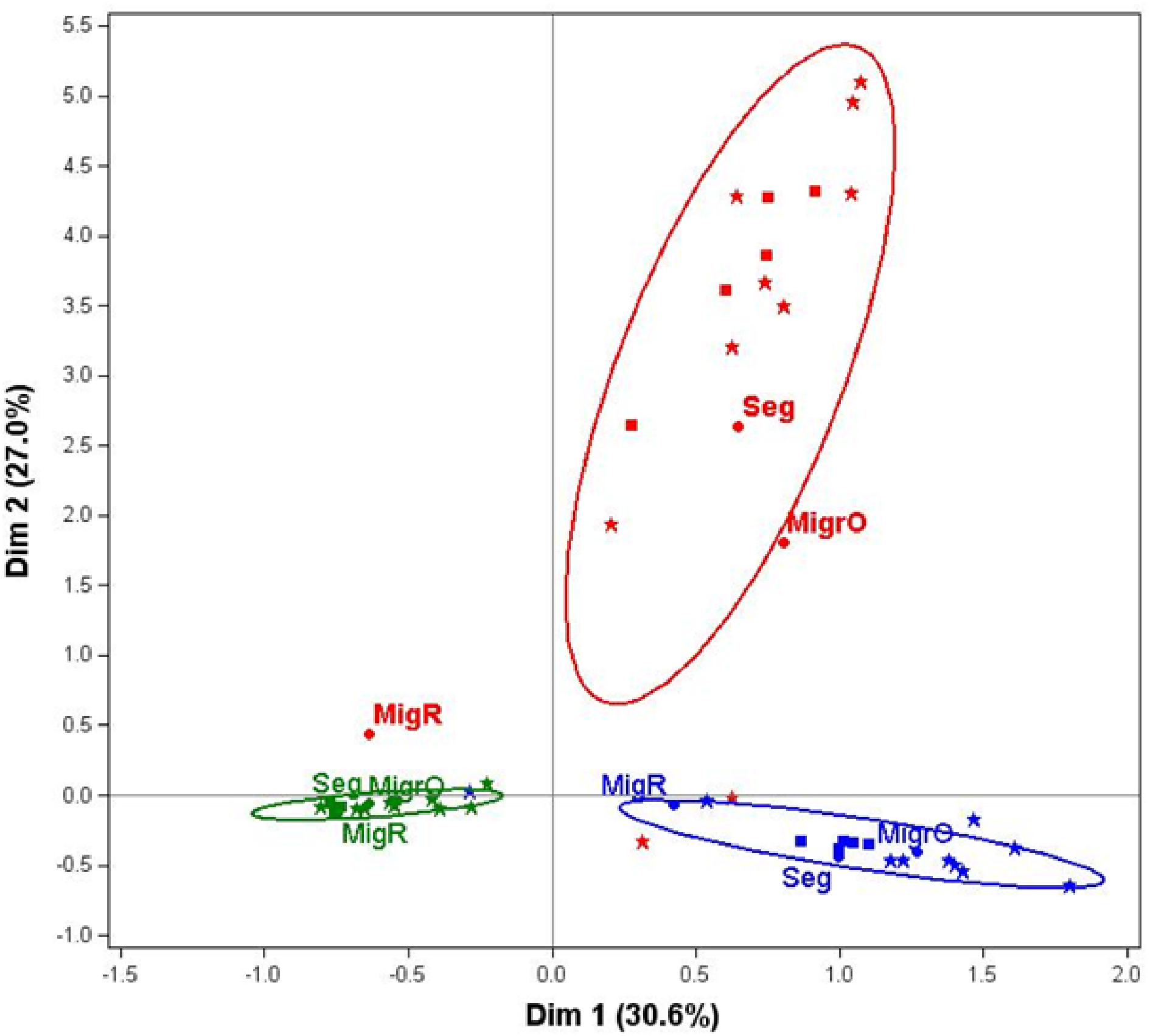
Correspondence Analysis biplot showing the association among classification of red deer trajectories into movement tactics (residency in green on the left; migration in blue on the right; dispersal in red at the top) as determined by the five different methods compared here (informed experts as squares; uninformed experts as stars; automated routines as circles, with the single routines indicated by the following labels: MigR = ‘NSD’, Seg = ‘Segmentation’, MigrO = ‘MigrO/Stop@’). Confidence ellipses were drawn for each movement tactic, with the size indicating the consistency of the classification.

## DISCUSSION

Using red deer movement data across the European continent, we show that the classification of annual movement trajectories into migratory, resident, and dispersal behaviour is possible through both expert-based assessments and automated routines, but with variable levels of accuracy and precision. Informed experts, that is ungulate ecology experts using a common definition of migration and disposing of environmental information and visual outputs of the automated routines, provided highly precise classifications (*κ*=0.77; considered our ground truth for subsequent accuracy tests). Instead, without a common definition for migration and no environmental or contextual knowledge (i.e. uninformed), expert-based assessments had good accuracy (*κ*=0.65) but precision was sensitive to outliers and much lower than for informed experts (*κ*_uninformed_=0.34 *versus κ*_informed_=0.77). The classification results from the automated routines ‘MigrO/Stop@’ and ‘Segmentation’ had a good precision among them (*κ*=0.64), as well as good accuracy with respect to the ground truth (*κ*_MigrO/Stop@_=0.71, *κ*_Segmentation_=0.68). On the contrary, ‘NSD’ had low accuracy (*κ*=0.28) and it lowered the precision across the three routines drastically (*κ*_NSD-MigrO/Stop@-Segm_=0.29 versus *κ*_MigrO/Stop@-Segm_=0.64). The Correspondence Analysis evidenced that, in general, residency, migration and dispersal were well discriminated from each other by all methods, with the exception of dispersal for ‘NSD’.

### Automated procedures, with humans in the loop: optimising the classification of wildlife movement behaviour

By comparing three commonly used automated routines across a large dataset of red deer trajectories, generalisable advantages and disadvantages of each method emerge beyond single population or system contexts. One of our central findings is that methods retaining spatially explicit information (i.e., ‘MigrO/Stop@’ and ‘Segmentation’) performed substantially better and more consistently across various trajectories compared to a distance-based-only metric (i.e., ‘NSD’). Moreover, it is known that the NSD approach strongly depends on the start date considered (Singh et al. 2016), making it less suited for automated, unsupervised use.

Parameterisation can be a limiting factor, especially in studies at smaller scales or on species with lesser known ecology. Our ‘NSD’, ‘MigrO/Stop@’, and ‘Segmentation’ approaches had 2, 3, and 5 specified parameters, respectively. Sensitivity analyses evidenced that all three methods were robust to 10% changes in these parameters, and consistently so across migratory, resident and dispersal classifications (Appendix B). Nevertheless, ‘Segmentation’ was most sensible to the maximum number of segments allowed (up to 3.83% more migrants identified), and ‘MigrO/Stop@’ was most sensible to the presence threshold, which defines the minimum time lag necessary to consider a dense region as a stay region (Appendix B). Indeed, combining methods and metrics to explore and classify migratory behaviour helps identify method-specific sensitivities, and overcome them, as has been suggested early on (Cagnacci et al. 2016), and confirmed by this analysis. Recent and ongoing advances in the field of animal migration address this realisation, and propose novel classification methods which rely less heavily (or not) on parametric assumptions (Kadlec et al. 2026; Beal et al. In prep.); which combine multiple metrics to level out method-specific discrepancies (Thompson et al. 2024; Common et al. 2026; Kadlec et al. 2026; Beal et al. In prep.); and which explicitly quantify classification uncertainty (Kadlec et al. 2026; Beal et al. In prep.).

The high precision of informed experts classification, used as ground truth, likely depends on the gestaltic vision of the movement patterns by the human eye, as well as an agreed definition of migration. Our study case shows that, although impractical for large datasets, and obviously non repeatable, expert knowledge on the ecology and biology of migratory species can provide validation to automated routines. This ‘human in the loop’ component becomes particularly relevant as AI applications expand and promise the possibility to predict animal behaviour beyond the availability of empirical datasets (Kay et al. 2026). Yet, only a clear definition for the movement tactics under consideration can actually lead to consistency, as the stark contrast in precision between informed and uninformed expert assessments highlights. Despite multiple papers attempting to define migration, it is a complex phenomenon that spans different spatio-temporal scales, and even generations for invertebrates (Dingle and Drake 2007). Our results show that an operational definition of migration, especially regarding timing and resolution of migratory behaviour (see also Beal et al. In prep.), leads to better define the parameters of automated procedures, account for their sensitivity, and validate their outputs.

### Are classification discrepancies among methods linked to the movement continuum?

While our results show that at least some automated methods can classify movement behaviour with good precision and accuracy, they also highlight the difficulty of doing so precisely, accurately, and reproducibly. The classification inconsistencies among automated routines, and among expert assessments, should not be overlooked, as they may be rooted both in routine implementation and assumptions, in operational definitions of the movement tactics under consideration (discussed above), in the inherent complexity of movement, or the dynamics in the external context where migration occurs.

Migration, residency and dispersal are not simple, strictly categorical phenomena, but belong to a continuous gradient of movement tactics, depending on individual life-history, external context, and overall plasticity (Ball et al. 2001; Cucherousset et al. 2005; Cagnacci et al. 2011; van de Kerk et al. 2021). Concretely, some trajectories along this continuum may simply be easier to classify than others: indeed, highly stereotyped or typical, “textbook-like” trajectories for migratory, resident, or dispersal behaviour can often be classified with a lower level of error or of uncertainty, compared to “mixed” or “less-stereotyped” behaviours (Cagnacci et al. 2016) likely falling on intermediate positions along the movement continuum. This is even evident for some movement tactics entirely, as observed in our correspondence analysis: residency is easily identified with all approaches, whereas dispersal is the most problematic behaviour to accurately identify (Hewison et al. 2021). Moreover, the success of automated routines and expert-based approaches in accurately and precisely classifying behaviour likely depends on the species under consideration as well, as some species are more likely than others to display partial migration, facultative migration, migratory plasticity, and/or intermediate behaviours on the continuum (Cagnacci et al. 2016; Harrison et al. 2017; Watts et al. 2018; Berg et al. 2019; Sawyer et al. 2019).

To bridge the gap between existing methods and the conceptualisation of movement behaviour along a continuum, we envision as a natural next step a classification method or index actually based on and expressing the continuum. So far, methodological approaches addressing this problem were based on a single metric or approach (Damiani et al. 2016, Gurarie et al. 2017). Building on the need to combine different metrics to consistently describe movement tactics, Beal et al. (In prep.) are developing a model (and a user-friendly R package, *MigPred*) that estimates the probability an animal performed a migratory movement during a specified time period based on a set of movement metrics derived from the tracking data. This probability, a continuous metric, quantifies the certainty of an underlying model to detect and classify the extreme outcomes of ‘migration’ or ‘residency’, with intermediate values being interpreted as the extent to which an individual exhibited migratory movements over the specified period, or in other words, its position along the movement continuum.

Classification discrepancies among approaches or difficulties in identifying behaviour may also stem from intermediate or complex environmental dynamics. For example, under global climate and environmental change, environmental fluctuations in space and time may become less predictable (Aikens et al. 2020) or decouple resource availability and the spatial scale of resource heterogeneity (Teitelbaum et al. 2015) from local conspecific densities in ways that diverge from historical baselines, reducing how well movement behaviours track actual conditions, especially in less plastic species (Hale et al. 2016). Even in behaviourally plastic populations, rapid environmental change may produce transitional movement states or patterns during within-lifetime or inter-generational learning, demographic filtering, or natural selection (Bautista and Crespel 2021), making discrete movement classifications more difficult to resolve unambiguously precisely when accurate classifications are most critical for monitoring and understanding global change impacts.

### Importance of migrations across taxa, and how classification can contribute to saving them

Animal migration plays a key role in determining individual fitness and shaping population dynamics (Rotics et al. 2017; Acker et al. 2021; Soriano-Redondo et al. 2023; Witczak et al. 2024), but it also drives fundamental ecosystemic processes beyond the focal species, from food provisioning to predators and scavengers to seed dispersal and nutrient cycling (Bauer and Hoye 2014; Somveille and Ellis-Soto 2022; Roman et al. 2025; Ferraro et al. 2026). Yet the rapid environmental changes outlined above are leading to alarming declines in migration across taxa (Harris et al. 2009; Nandintsetseg et al. 2019; Davidson et al. 2020; Kauffman et al. 2021). In this context, conservation and management require (and will keep requiring in the future) straightforward, broadly applicable methods to classify movement behaviour in order to monitor and understand the impacts of environmental change on species, as well as to guide policy decisions and mitigation actions that preserve migratory behaviour (Kauffman et al. 2021; Cooke et al. 2024), or even restore it (Barker et al. 2022). While strong science-to-policy links do exist, such as the publication of maps able to guide infrastructural development or establishment of protected areas which account for animal migration (Malpeli et al. 2020; Kauffman et al. 2021; Mueller et al. 2026; see the Atlas on Animal Migration at the Convention on the Conservation of Migratory Species of Wild Animals; https://www.cms.int/topics/atlas-animal-migration), such spatially explicit conservation planning remains out of reach for most species due to a critical lack of knowledge on their migratory status worldwide (Mumme et al. In prep). Emerging simulation-based frameworks and large-scale predictive models, including AI-based models, offer promising ways to predict migrations and their threats under global change (Howard et al. 2024; Kay et al. 2026). In order to realise this potential however, we still need automated classification approaches that we can trust, whose ecological outputs we understand, and that keep human knowledge in the loop, providing the empirical inputs needed to validate large-scale predictions for a fundamental behaviour that is disappearing at a faster pace than we can even track and understand it

## Acknowledgements

This paper was conceived of and written within the EUROMAMMALS collaborative project (paper 20 of the EURODEER series; https://www.eurodeer.org). We are grateful to all members of EUROMAMMALS and Vectronic Aerospace for supporting the initiative. The EUROMAMMALS spatial database is hosted by Fondazione Edmund Mach, Trento, Italy.

An initial version of this work was supported by the Italy-France University Galileo project (to S.F. and Lucie Debeffe).

## APPENDICES

## APPENDIX A - SAMPLE POPULATIONS

We analysed GPS data from 21 red deer populations across Europe as reported below. IDs and population names match those used by the EUROREDDEER database.

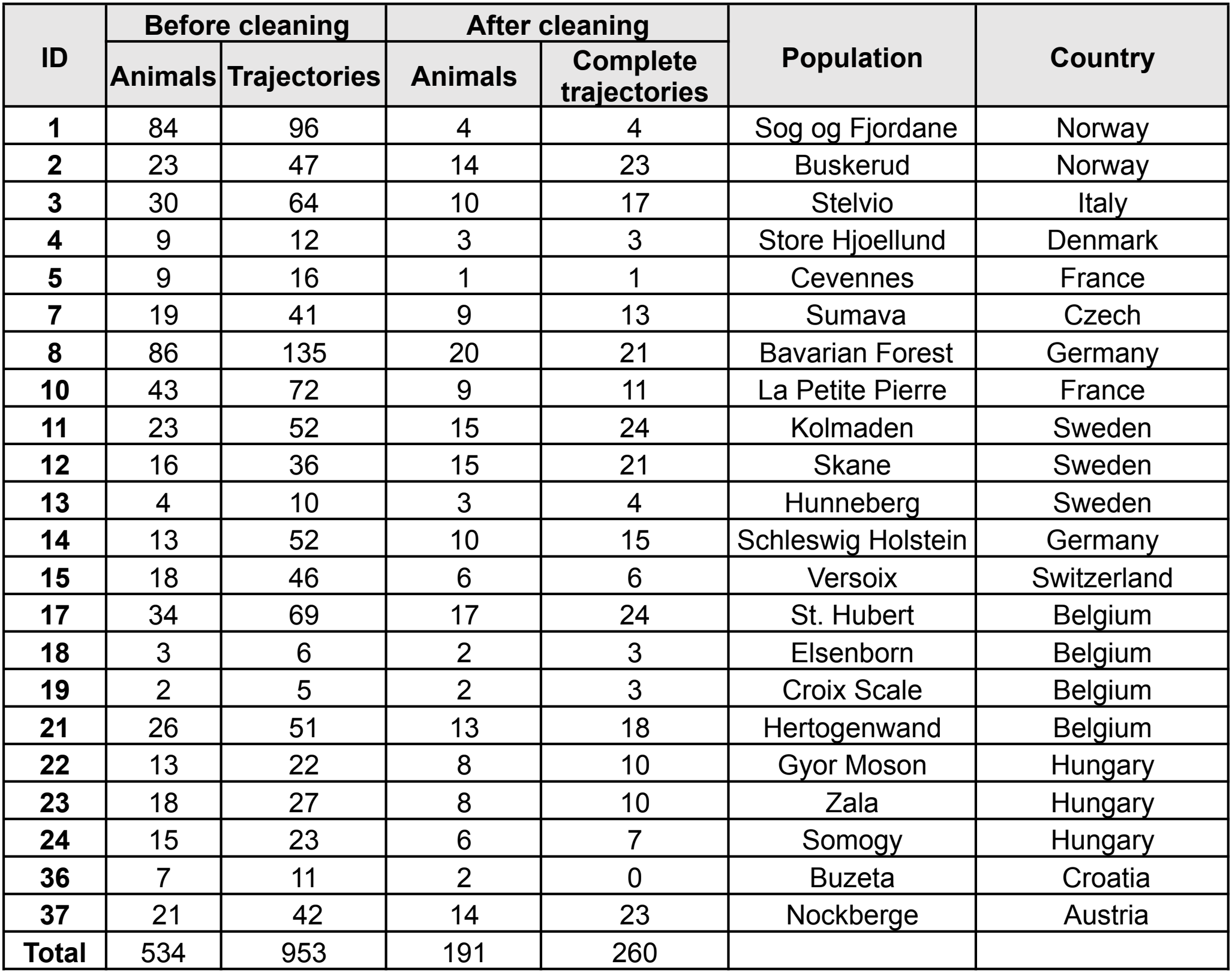

| **ID** | **Before cleaning** |  | **After cleaning** |  | **Population** | **Country** |
|  | **Animals** | **Trajectories** | **Animals** | **Complete trajectories** |  |  |
|---|---|---|---|---|---|---|
| **1** | 84 | 96 | 4 | 4 | Sog og Fjordane | Norway |
| **2** | 23 | 47 | 14 | 23 | Buskerud | Norway |
| **3** | 30 | 64 | 10 | 17 | Stelvio | Italy |
| **4** | 9 | 12 | 3 | 3 | Store Hjoellund | Denmark |
| **5** | 9 | 16 | 1 | 1 | Cevennes | France |
| **7** | 19 | 41 | 9 | 13 | Sumava | Czech |
| **8** | 86 | 135 | 20 | 21 | Bavarian Forest | Germany |
| **10** | 43 | 72 | 9 | 11 | La Petite Pierre | France |
| **11** | 23 | 52 | 15 | 24 | Kolmaden | Sweden |
| **12** | 16 | 36 | 15 | 21 | Skane | Sweden |
| **13** | 4 | 10 | 3 | 4 | Hunneberg | Sweden |
| **14** | 13 | 52 | 10 | 15 | Schleswig Holstein | Germany |
| **15** | 18 | 46 | 6 | 6 | Versoix | Switzerland |
| **17** | 34 | 69 | 17 | 24 | St. Hubert | Belgium |
| **18** | 3 | 6 | 2 | 3 | Elsenborn | Belgium |
| **19** | 2 | 5 | 2 | 3 | Croix Scale | Belgium |
| **21** | 26 | 51 | 13 | 18 | Hertogenwand | Belgium |
| **22** | 13 | 22 | 8 | 10 | Gyor Moson | Hungary |
| **23** | 18 | 27 | 8 | 10 | Zala | Hungary |
| **24** | 15 | 23 | 6 | 7 | Somogy | Hungary |
| **36** | 7 | 11 | 2 | 0 | Buzeta | Croatia |
| **37** | 21 | 42 | 14 | 23 | Nockberge | Austria |
| **Total** | 534 | 953 | 191 | 260 |  |  |

## APPENDIX B - SENSITIVITY ANALYSIS

We conducted a sensitivity analysis to evaluate the extent with which changes in parameters influence the outputs from the automated routines. For the three approaches, the analysis was run twice per parameter, with a change of −10% or +10% for each parameter at a time.

For the ‘NSD’ automated routine using *migrateR*, users can specify up to 24 input parameters that are otherwise automatically estimated by the algorithm. We specified only 2 parameters (i.e. the minimum time in the summer range, set to 30 days; and the minimum migration distance, set to 2 km, as specified in the Methods section). All 22 other parameters were automatically estimated by the algorithm. We performed the sensitivity analysis by changing each of the 24 parameters by +10% and −10%, and recording model outputs. For ‘MigrO/Stop@’, the three parameters (d, p and n) were similarly evaluated. For the ‘Segmentation’ approach, the sensitivity analysis included five parameters. The maximum number of segments and the minimum duration of a segment are the two parameters set for the segmentation phase; the threshold values for the Bhattacharya index, percentage of overlapping seasonal ranges to define migration, residency and dispersal are the three parameters set for the classification phase. After each run, we calculated the percentage of changes observed on the resulting proportion of migrant, resident and disperser classified, compared to the outputs of the reference parametrization. Then, each parameter and each method were associated with their corresponding mean percentage of changes observed on the classification outputs.

For the three methods, the classification was robust to a 10% change of parameters. The impact of these −10% and +10% changes was comparable for the 3 movement tactics, and the changes in proportion of migrant, resident and dispersal did not exceed 1%. However, when an alternative configuration of *migrateR* was used, ‘NSD’ classification outputs could substantially change (up to 13% when more than 2 out of 24 parameters were manually specified). However, within a specific configuration of *migrateR* (i.e. the choice of parameters which were manually set *vs* those automatically estimated by the algorithm), the parametrization of ‘NSD’ was robust to −10% and +10% changes in parameter values. The ‘Segmentation’ approach was more sensible to changes in the maximum number of segments allowed, with a 3.83% higher proportion of migrants found when more segments were allowed. ‘MigrO/Stop@’ was more sensible to the presence threshold, which defines the minimum time lag necessary to consider a dense region as a stay region.

## APPENDIX C - VISUAL INFORMATION PROVIDED TO OBSERVERS

The two expert groups classifying red deer trajectories into movement tactics in this study (the informed and uninformed experts) used differing sets of visual information, derived from the automated routines, for their visual classification. The informed experts used six visual outputs of the three automated routines (Fig.C1): (a) a trajectory represented on a XY plot, colour-coded by months (Fig.C1a); (b) a plot visualizing Net Squared Displacement (‘NSD’) coloured by month (Fig.C1b); (c) a trajectory represented on a XY plot, coloured by movement state derived from the ‘Segmentation’ analysis (Fig.C1c); (d) segmentation analysis output visualizing different states (‘Segmentation’) (Fig.C1d); (e) 90% Kernel home ranges computed for segments of trajectories as identified by the ‘Segmentation’ analysis (colour-coded); (f) locations coloured according to spatio-temporal clusters identified by ‘MigrO/Stop@’. Uninformed experts instead used only information from panels a and b.

**Figure C1.**
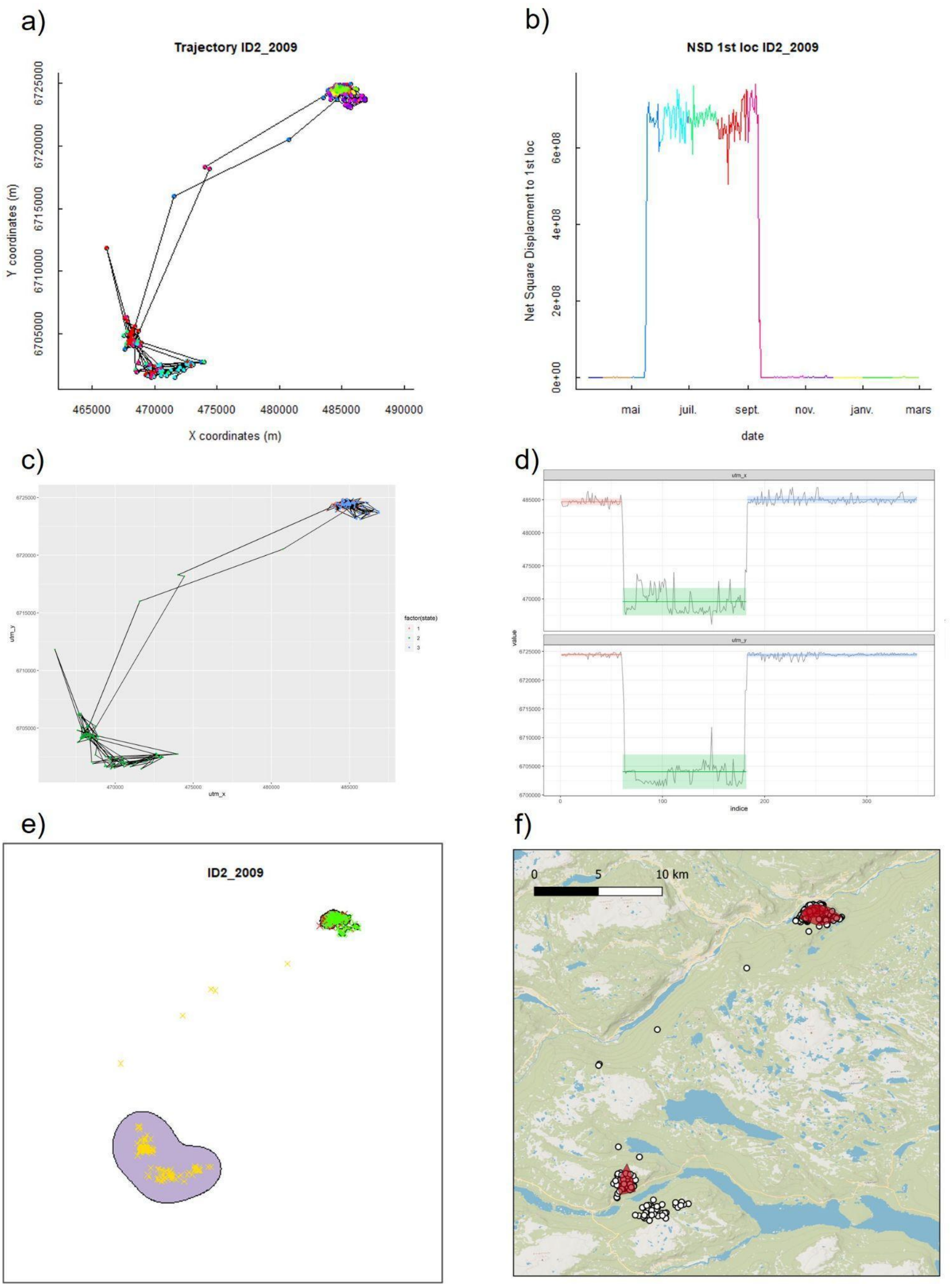
Visual information for classification by experts. Informed experts used all shown panels (a-f) as visual guidance during classification, uninformed experts used only information of panel a and b.

## APPENDIX D - CONTINGENCIES OF THE CLASSIFICATION OF MOVEMENT TACTICS

We report the contingencies of the classification of the 260 trajectories for the three movement tactics, for informed experts (Table D1), automatic routines (Table D2) and uninformed experts (Table D3). The biases in the classification by automatic routine NSD (Table D2) and uninformed expert 1 (U1, Table D3) look evident.

**Table D1.** Contingency table reporting the classification by the five informed experts (I1 - I5).

|  | I1 | I2 | I3 | I4 | I5 |
|---|---|---|---|---|---|
| Migratory | 113 | 97 | 100 | 101 | 99 |
| Resident | 137 | 152 | 147 | 141 | 148 |
| Dispersal | 10 | 11 | 13 | 18 | 13 |

**Table D2.** Contingency table reporting the classification by the three automatic routines.

|  | **NSD** | **MigrO** | **Segmentation** |
|---|---|---|---|
| **Migratory** | 163 | 71 | 88 |
| **Resident** | 56 | 166 | 154 |
| **Dispersal** | 41 | 23 | 18 |

**Table D3.**
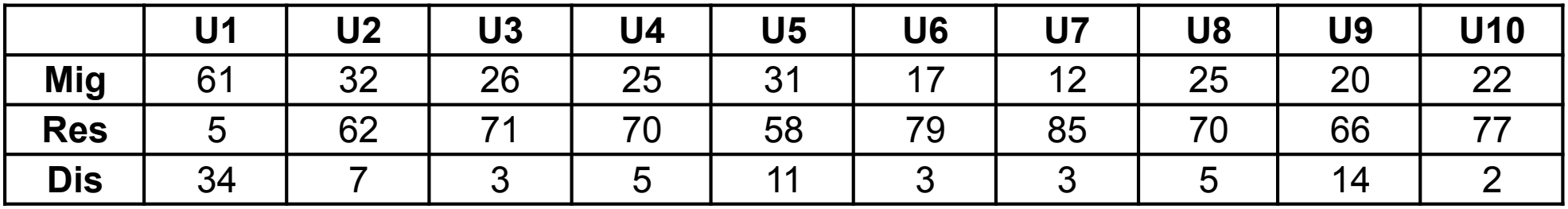
Contingency table reporting the classification by the ten uninformed experts (U1 - U10). Legend: Mig = Migratory; Res = Resident; Dis = Dispersal.

|  | **U1** | **U2** | **U3** | **U4** | **U5** | **U6** | **U7** | **U8** | **U9** | **U10** |
|---|---|---|---|---|---|---|---|---|---|---|
| **Mig** | 61 | 32 | 26 | 25 | 31 | 17 | 12 | 25 | 20 | 22 |
| **Res** | 5 | 62 | 71 | 70 | 58 | 79 | 85 | 70 | 66 | 77 |
| **Dis** | 34 | 7 | 3 | 5 | 11 | 3 | 3 | 5 | 14 | 2 |

